# Primary Cilia Underlie Lung Initiation and Mesenchymal Regulation of Distal Airway Morphogenesis

**DOI:** 10.64898/2026.12.22.776144

**Authors:** Shimaa Ali, Aimin Liu

**Affiliations:** Department of Biology, Eberly College of Medicine, Huck Institute of Life Sciences, The Pennsylvania State University, University Park, PA, 16802, USA; Faculty of Veterinary Medicine, Sohag University, Sohag, 82524, Egypt

**Keywords:** *Ift20*, *Ift88*, Hh signaling, branching morphogenesis, congenital lung malformation

## Abstract

Congenital lung malformations result from disruptions in embryonic lung development and can be fatal at birth. Lung morphogenesis depends on continuous interactions between the airway endoderm and the adjacent mesenchyme, through key signaling pathways. The primary cilium, a non-motile, microtubule-based organelle, is a crucial mediator of many of these signaling pathways. However, the roles of primary cilia in mammalian lung development have not been thoroughly investigated. In this study, we reveal the absolute requirement of primary cilia for lung initiation using *Ift20* and *Ift88* null mutants, which lack primary cilia in all tissues. We find that the *NKX2.1+* lung progenitors failed to form in the absence of cilia, highlighting a crucial role of primary cilia in lung initiation. Loss of cilia impaired Hh signaling, as indicated by reduced expression of Hh target genes, and was accompanied by decreased *Wnt2, Wnt2b, and Bmp4*, key mesenchymal signals required for *Nkx2.1* induction. Together, these findings suggest that primary cilia are required for lung initiation by mediating Hh-dependent signaling. Moreover, we reveal tissue-specific roles of cilia in lung development through tissue-specific knockout of *Ift20*. Interestingly, although the epithelial cilia appear to be dispensable for lung development, the loss of mesenchymal cilia severely disrupted lung branching morphogenesis, leading to abnormal prenatal cystic formation. Mesenchymal *Ift20* knockout lungs also exhibited defective airway smooth muscle development and impaired distal epithelial differentiation, indicating that mesenchymal cilia are required for proper epithelial-mesenchymal signaling during lung development. In conclusion, our study highlights an early requirement of cilia in lung initiation, and a late, mesenchyme-specific role in branching morphogenesis and cellular differentiation. Our results provide new insights into the mechanisms underlying congenital lung malformations.

## Introduction

Congenital lung malformations (CLMs) are developmental abnormalities affecting the airways, lung parenchyma, pulmonary vasculature, or a combination of these structures (Abbey et al., 2014). These malformations arise from disruption in embryonic lung development and are life-threatening in the most severe cases. Prevention and early intervention for these malformations require a thorough understanding of the molecular mechanisms underlying normal lung development. The primary cilia are cell surface extensions present in both the epithelial and mesenchymal compartments of the lung, and partial loss of cilia disrupts lung growth and airway branching (Zeng et al., 2024). However, it remains unclear how lung development is affected by the complete loss of cilia, and whether there are tissue-specific requirements for primary cilia in embryonic lung development.

In mice, lung development begins with establishment of the respiratory domain in the ventral anterior foregut endoderm at embryonic day (E) 9.5, marked by expression of the transcription factor *Nkx2-1*, whereas the dorsal anterior foregut endoderm forms the future esophagus (Herriges and Morrisey, 2014; Morrisey and Hogan, 2010). Within this domain, the two primary epithelial lung buds emerge and undergo multiple rounds of stereotypic branching to form a complex airway tree through a process called branching morphogenesis (Herriges and Morrisey, 2014; Morrisey and Hogan, 2010). Following branching morphogenesis, the lung epithelium progresses through the canalicular and saccular stages, where the pulmonary mesenchyme thins and the distal airspaces expand to form saccules, increasing the epithelial surface area. Concurrent development of the pulmonary vasculature and differentiation of the distal epithelium into alveolar type 1 (AT1) and type 2 (AT2) cells prepare the lung for gas exchange after birth (Herriges and Morrisey, 2014; Morrisey and Hogan, 2010). These developmental events depend on reciprocal communication between the lung epithelium and the surrounding mesenchyme, mediated by many pathways including hedgehog (Hh), fibroblast growth factor (FGF), bone morphogenetic protein (BMP), and wingless-related integration site (Wnt) pathways (Morrisey and Hogan, 2010). Beyond molecular signaling, mechanical forces also influence the growth and branching of the developing airway epithelium (Conrad et al., 2021; Goodwin and Nelson, 2020; Mohr-Allen et al., 2025; Nelson et al., 2017).

Sonic hedgehog (SHH), one of the three mammalian Hh proteins, is important for lung specification, primary bud formation, and branching morphogenesis (Litingtung et al., 1998; Pepicelli et al., 1998; Rankin et al., 2016). *Shh* is expressed in the lung tubules, while its receptor *Ptch1* and other downstream targets, including *Gli1* and *Foxf1*, are expressed in the surrounding mesenchyme, supporting the role of SHH in epithelial-mesenchymal crosstalk (Bellusci et al., 1997a; Pepicelli et al., 1998). SHH regulates the expression of these target genes through the transcription factors GLI2 and GLI3 (Briscoe and Thérond, 2013; Fernandes-Silva et al., 2017; Li et al., 2004). Disruption of *Shh* or key pathway components of Hh signaling impairs lung development (Chuang et al., 2003; Grindley et al., 1997; Pepicelli et al., 1998). GLI2 and GLI3 act cooperatively downstream of SHH to drive lung initiation (Motoyama et al., 1998). SHH also regulates lung development in part through regulating the expression of other signaling molecules, including *Fgf10*, *Wnt2/2b*, and *Bmp4*, whose disruption severely disrupts lung development, ranging from abnormal branching to lung agenesis (Fernandes-Silva et al., 2017; Goss et al., 2009; Rankin et al., 2016; Sekine et al., 1999). During respiratory specification, SHH promotes mesenchymal expression of *Wnt2*, *Wnt2b*, and *Bmp4*, which signal back to the foregut endoderm to induce respiratory fate (Goss et al., 2009; Rankin et al., 2016). During subsequent branching morphogenesis, SHH spatially restricts mesenchymal *Fgf10* expression to coordinate epithelial bud outgrowth; and loss of *Shh* results in expanded *Fgf10* expression and abnormal branching (Fernandes-Silva et al., 2017; Pepicelli et al., 1998). SHH also regulates the expression of *Wnt2* and *Bmp4* at this stage, both of which are required for proper lung growth and branching and are downregulated in the mesenchyme of the *Shh* null mutants (Fernandes-Silva et al., 2017; Pepicelli et al., 1998).

The primary cilia concentrate diverse signaling machinery to sense extracellular cues and function as signaling hubs coordinating cellular responses to the surrounding environment (Anvarian et al., 2019; Delling et al., 2013; Hilgendorf et al., 2016; Mill et al., 2023). The biogenesis of cilia requires the functions of intraflagellar transport (IFT) proteins such as IFT20 and IFT88, the loss of which leads to complete cilia ablation and embryonic lethality in mice (Follit et al., 2006; Haycraft et al., 2007; Jonassen et al., 2008; Murcia et al., 2000; Pazour et al., 2000). It is known that in mammals, primary cilia are critical mediators of Hh signaling (Liu et al., 2005; Liu et al., 2015; Zeng et al., 2010). We have recently shown that partial cilia loss caused by the loss of *Inturned* (*Intu*), encoding one of the CPLANE proteins, severely impairs growth and branching of the embryonic mouse lung through decreasing cilia-dependent Hh signaling (Zeng et al., 2024). Furthermore, partial cilia loss in chicken and other mouse mutants has also been associated with milder lung growth and branching defects (Davey et al., 2014; Goggolidou et al., 2014; Lee and Ko, 2020; Tong et al., 2017). However, the presence of some cilia in these mutants suggests that the primary cilia may play a more important role in lung development than revealed by the phenotype of these mutants.

In the current study, we report that complete ablation of primary cilia in *Ift20* and *Ift88* mutant embryos disrupts respiratory initiation, and this is associated with loss of induction of *Wnt2/2b* and *Bmp4* in the mesoderm surrounding *Shh*-expressing ventral foregut. Furthermore, we show that the loss of mesenchymal cilia disrupted branching morphogenesis, leading to cystic dilation of the distal airways, impaired airway smooth muscle, and distal epithelial differentiation. In contrast, the complete loss of cilia in *Shh*-expressing airway epithelium did not result in any lung developmental defects, arguing against the direct requirement for cilia in fluid flow-regulated lung tubulogenesis. In summary, our results revealed an essential role of cilia in respiratory initiation, and a mesenchyme-specific requirement for cilia in branching morphogenesis and cellular differentiation.

## Results

### Primary cilia are essential for lung initiation

To determine the requirement of primary cilia for lung initiation, we examined mouse null mutants for two IFT genes, *Ift20* and *Ift88*, which are both required for primary cilia biogenesis in all tissues (Jonassen et al., 2008; Murcia et al., 2000). Consistent with previous reports, these mutant embryos exhibited severe developmental defects at E9.5, E10.5 and E11.5, including small body size and neural tube defects (Fig. 1A). Mutant embryos also exhibited enlargement of the pericardial sac, indicative of cardiac insufficiency and the likely cause of lethality, along with a failure of embryonic turning (Haycraft et al., 2007; Heydeck and Liu, 2011; Murcia et al., 2000) (Fig. 1A). To confirm the complete absence of primary cilia in both mutants, we performed immunofluorescence staining for the ciliary membrane marker ARL13B. At E9.5, wild-type embryos showed clear Arl13b-positive cilia, whereas cilia were completely absent in both *Ift20^-/-^* and *Ift88^-/-^* embryos (Fig. 1B). Lung and tracheal initiation in mice is marked by the presence of *Nkx2-1*-expressing respiratory progenitor cells in the ventral foregut endoderm at E9; then these cells form the trachea and the bilateral lung buds (Herriges and Morrisey, 2014). To examine how the complete loss of primary cilia affects lung initiation and progression, we examined *Nkx2-1* expression by immunofluorescence. At E9.5, wild-type embryos showed clear *Nkx2-1* expression marking the respiratory progenitors in the ventral foregut endoderm. In contrast, in both *Ift20^-/-^* and *Ift88^-/-^* embryos, *Nkx2-1*+ respiratory progenitors are completely absent (Fig. 1C). These results suggest a crucial role of primary cilia in lung initiation.

**Figure 1:**
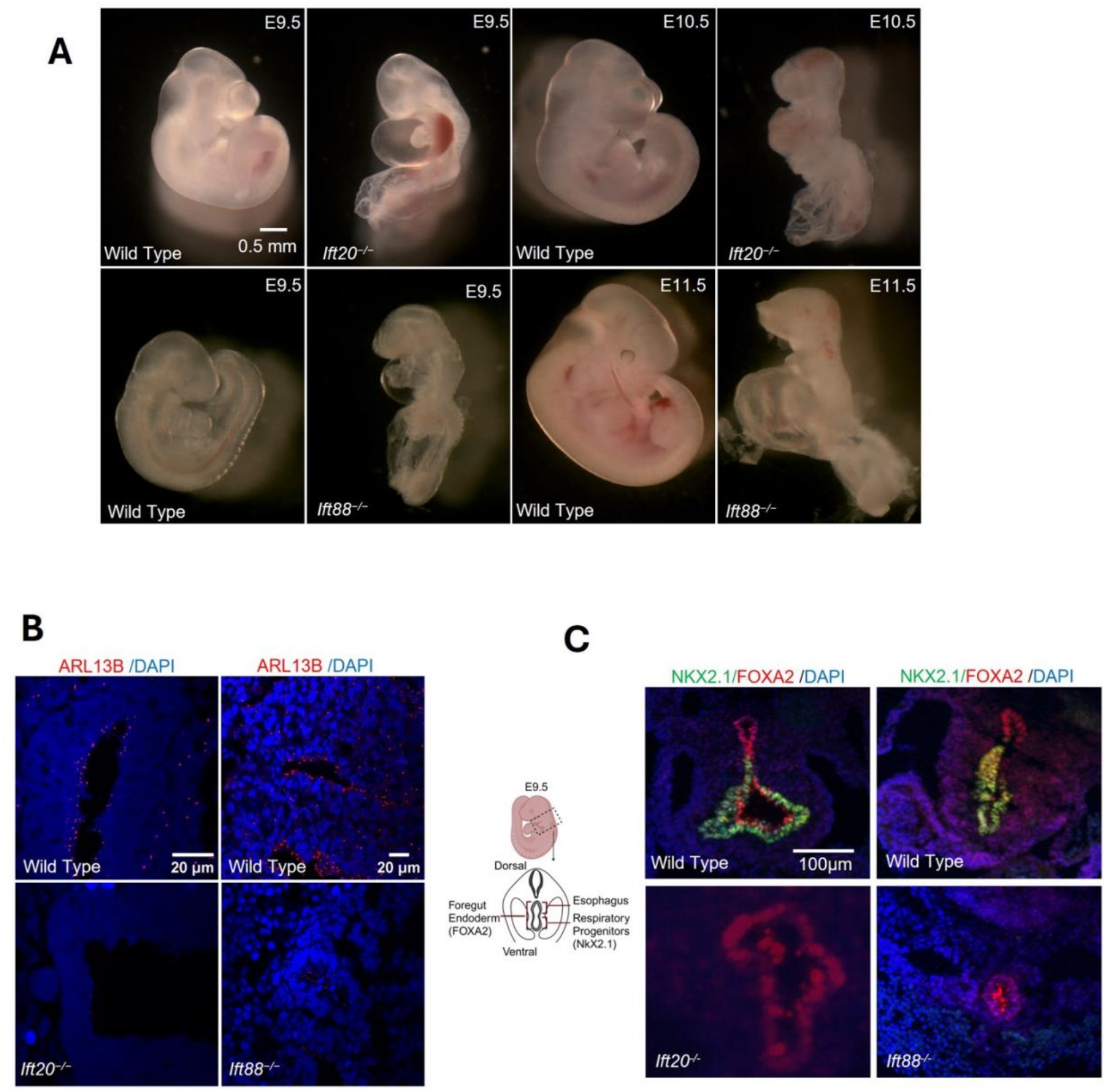
Primary cilia are required for respiratory initiation. (A) Dark-field images of lateral views of wild-type (WT), *Ift20^−/−^* and *Ift88^−/−^* embryos at E9.5, E10.5, and E11.5. Sample sizes were as follows: E9.5, n = 53 WT and 13 *Ift20^−/−^*; E10.5, n = 21 WT and 3 *Ift20^−/−^*; E9.5, n = 25 WT and 9 *Ift88^−/−^*; E11.5, n = 4 WT and 5 *Ift88^−/−^*. (B) Cilia were visualized through ARL13B immunofluorescence (red) on transverse sections at the thoracic level, and nuclei were shown with DAPI (blue) in WT, *Ift20^−/−^* and *Ift88^−/−^* mutant embryos at E9.5. (C) NKX2-1 immunofluorescent images on transverse sections at the thoracic level showing failure of lung initiation in both E9.5 *Ift20^−/−^* and *Ift88^−/−^* embryos.

### Loss of primary cilia disrupts Hh signaling and mesenchyme signals required for lung specification in the foregut lateral plate mesoderm

Primary cilia are essential signaling organelles that regulate Hh signaling in mammalian development (Huangfu et al., 2003; Liu et al., 2005). Previous studies showed that combined loss of *Gli2* and *Gli3* results in lung agenesis (Motoyama et al., 1998), and recent work demonstrated that *Gli2^−/−^;Gli3^−/−^* embryos failed to specify *Nkx2-1*+ respiratory progenitors, the same phenotype as what we observed in *Ift20^−/−^* and *Ift88^−/−^* embryos (Rankin et al., 2016) ( Fig. 1C). We therefore asked whether loss of primary cilia disrupts Hh signaling during lung specification. To address this, we examined the expression of the Hh-responsive genes *Gli1, Ptch1*, and *Foxf1* by RNA in situ hybridization. At E9.5, *Shh* expression in the ventral foregut was not altered in *Ift20^−/−^* and *Ift88^−/−^* mutant embryos (Fig. 2A). *Ptch1*, *Gli1* and *Foxf1* were robustly expressed in control foregut lateral plate mesoderm, consistent with active Hh signaling (Fig. 2A). In contrast, expression of all three genes was substantially downregulated or absent in the foregut lateral plate mesoderm of both *Ift20^−/−^* and *Ift88^−/−^* embryos at the same age (Fig. 2A), indicating that loss of primary cilia disrupts Hh signaling in the foregut mesenchyme.

**Figure 2:**
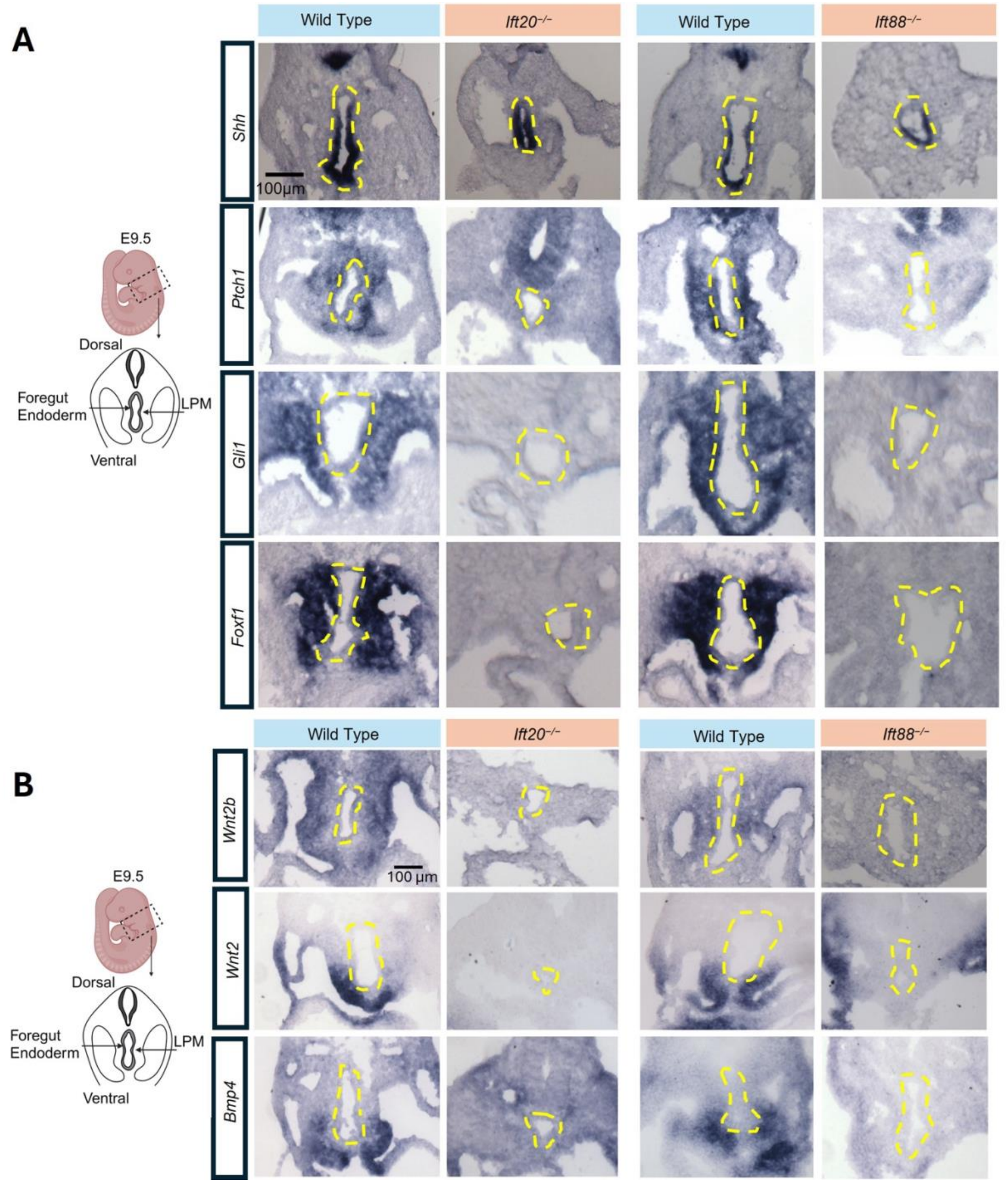
Primary cilia are required for Hh-dependent mesenchymal signaling during lung initiation. (A) RNA in situ hybridization on transverse sections at the thoracic level of E9.5 WT, *Ift20^−/−^*, and *Ift88^−/−^* embryos showing unchanged *Shh* expression, but either lost or significantly downregulated expression of the Hh target genes *Ptch1*, *Gli1*, and *Foxf1* in the lateral plate mesoderm of the foregut, indicating compromised Hh signaling. The yellow dotted line outlines the foregut endoderm. (B) RNA in situ hybridization on transverse sections at the thoracic level of E9.5 WT, *Ift20^−/−^*, and *Ift88^−/−^* embryos at E9.5 showing either lost or significantly downregulated expression of *Wnt2, Wnt2b*, and *Bmp4* in the lateral plate mesoderm of the foregut. The yellow dotted line outlines the foregut endoderm.

It is also known that mesenchymal signals, including *Wnt2, Wnt2b*, and *Bmp4*, are required for respiratory specification (Goss et al., 2009; Rankin et al., 2016). We therefore examined the expression of these genes in *Ift20^−/−^* and *Ift88^−/−^* mutant embryos. In E9.5 wild-type embryos, *Wnt2*, *Wnt2b* and *Bmp4* were expressed in the foregut lateral plate mesoderm (Fig. 2B). By contrast, this expression was markedly downregulated or lost in both *Ift20^−/−^* and *Ift88^−/−^* embryos (Fig. 2B). Taken together, these findings support a model in which primary cilia are required for lung initiation by mediating Hh signaling in the foregut mesenchyme, which in turn promotes the expression of *Wnt2, Wnt2b*, and *Bmp4*. These mesenchymal signals subsequently induce the *Nkx2-1+* respiratory progenitors.

### Loss of mesenchymal cilia leads to defects in lung development

Because primary cilia are present in both epithelial and mesenchymal cells in the developing lung (Zeng et al., 2024), we generated tissue-specific conditional *Ift20* knockout mice to examine whether cilia are required in either or both lineages for lung development. To investigate the exclusive roles of the mesenchymal cilia in lung development, we generated *Ift20^flox/flox^; Dermo1Cre* (*Ift20^Dermo1cKO^*) embryos, in which *Ift20* was removed broadly across the splanchnic mesoderm, including in the pulmonary mesenchyme (Chen et al., 2008; Šošić et al., 2003). Examination of lung morphology at various embryonic stages revealed that the control (*Ift20^flox/+^;Dermo1Cre*) lungs exhibited normal lobation, progressive growth through gestation with smooth lobe margins (Fig. 3A). By E14.5 the *Ift20^Dermo1cKO^* lungs were smaller than control littermates, and as development proceeded, *Ift20^Dermo1cKO^* lungs were markedly smaller than the control and displayed scalloped, irregular lobe margin, giving them a bumpy, cauliflower-like appearance (Fig. 3A). Consistently, lung-to-body weight ratio was significantly reduced in *Ift20^Dermo1cKO^* lungs compared to control littermates at E18.5 (Fig. 3B). In addition, histological analysis of control lungs at E18.5 showed normal saccular architecture, with large, uniform terminal saccules separated by thin septa (Fig. 3C). In contrast, *Ift20^Dermo1cKO^* lungs exhibited markedly simplified saccular structure, with smaller airspace, increased tissue density, and thickened septa, indicative of impaired saccular development (Fig. 3C). Because saccular expansion and septal thinning provide the structural template from which secondary septa later subdivide the terminal sacs into mature alveoli, this saccular defect is likely to compromise subsequent alveolarization and the formation of a properly expanded gas-exchange surface (Morrisey and Hogan, 2010). These findings suggest that primary cilia play an important role in the lung mesenchyme for normal lung growth. Notably, all five lobes still formed in *Ift20^Dermo1cKO^* lungs, indicating that the earliest events of lung development including lung specification and primary lobe formation occurred normally, suggesting that the cilia function in lung specification and initial branching was not completely disrupted in these conditional mutant embryos.

**Figure 3:**
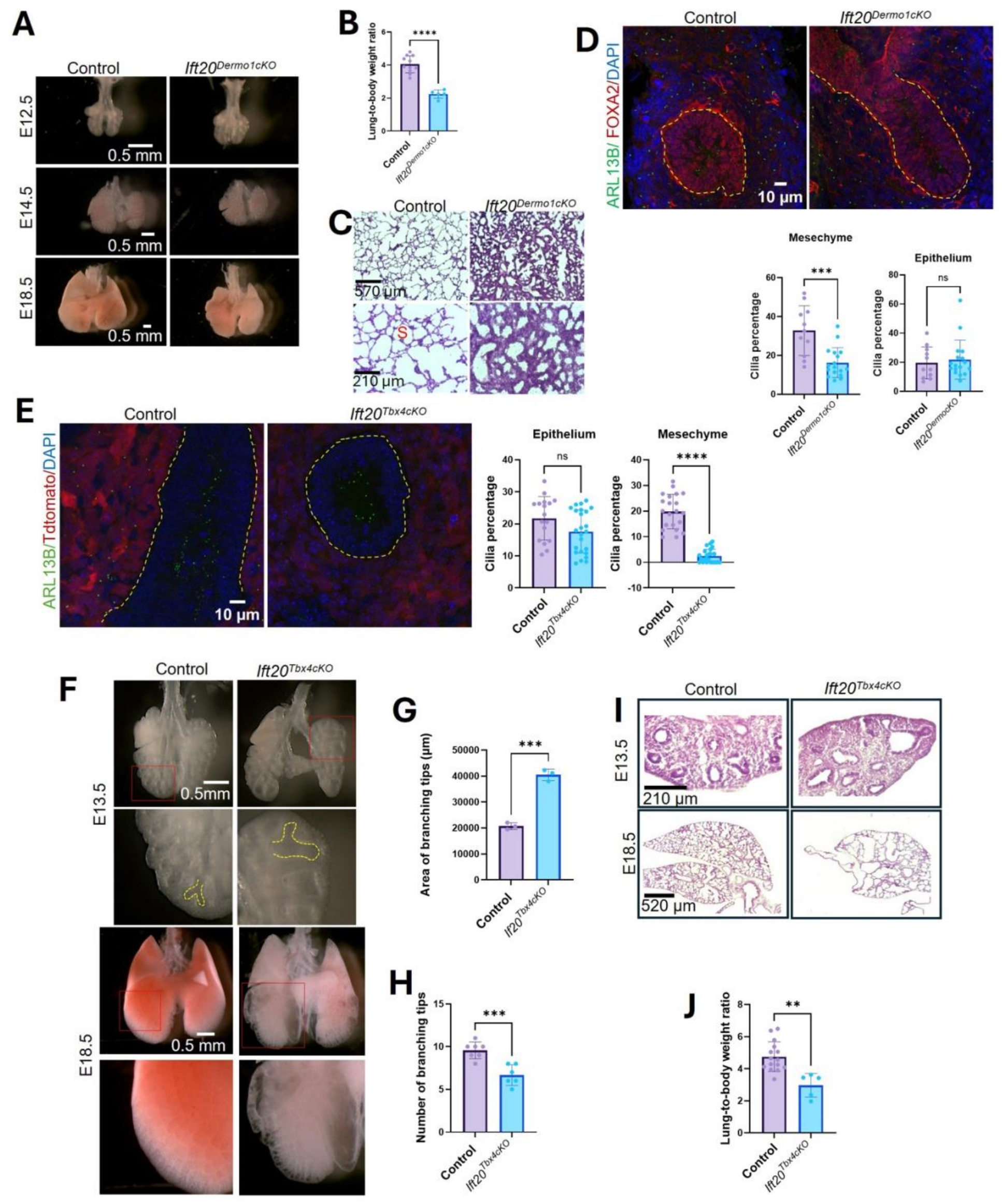
Removal of cilia from the lung mesenchyme affects lung development. (A) Dark-field images of control and *Ift20^Dermo1cKO^* lungs at E12.5, E16.5, and E18.5. The number of lungs analyzed was: E12.5, n = 22 control and 9 *Ift20^Dermo1cKO^*; E14.5, n = 23 control and 5 *Ift20^Dermo1cKO^*; E18.5, n = 24 control and 6 *Ift20^Dermo1cKO^*. (B) The lung-to-body weight ratio of *Ift20^Dermo1cKO^* embryos compared to control mice at E18.5. n= 5 control and 18 *Ift20^Dermo1cKO^* lungs (C) Hematoxylin and eosin (H&E)-stained lung sections of E18.5 control and *Ift20^Dermo1cKO^* lungs. S: Saccular space. (D) Immunofluorescence images and quantification of E12.5 control and *Ift20^Dermo1cKO^* lungs stained for ARL13B (green) to visualize primary cilia. Nuclei were shown with DAPI (blue), and lung airway tubules were labelled with FOXA2 (red). n= 7 control and 6 *Ift20^Dermo1cKO^* Lungs. The yellow dotted line outlines the lung tubules. (E) Immunofluorescence images and quantification of E13.5 control and *Ift20^Tbx4cKO^* lungs stained for ARL13B (green) to visualize primary cilia. Nuclei were marked with DAPI (blue), and lung mesenchyme was labelled with tdTomato (red). n= 5 control and 5 *Ift20^Tbx4cKO^.* The yellow dotted line outlines the lung tubules. (F) Dark-field images of E13.5 and E18.5 control and *Ift20^Tbx4cKO^* lungs. The number of lungs analyzed was: E13.5, n = 44 control and 21 *Ift20^Tbx4cKO^*; E18.0, n = 17 control and 5 *Ift20^Tbx4cKO^*. (G and H) Quantification of the branch tip numbers and areas of E13.5 control and *Ift20^Tbx4cKO^* lungs. *Ift20^Tbx4cKO^* lungs had fewer branches and an enlarged branch tip area compared with control lungs. Branch tip number was quantified in 7 control and 6 *Ift20^Tbx4cKO^* lungs, whereas branching tip area was measured in 3 lungs per group. (I) H&E-stained lung sections of E13.5 and E18.5 control and *Ift20^Tbx4cKO^* lungs. (J) The lung-to-body weight ratio of E18.5 control and *Ift20^Tbx4cKO^* lungs. n= 15 control and 5 *Ift20^Tbx4cKO^* lungs. All statistical analyses were performed using Student’s t-test. Significance levels: p>0.05 not significant (ns), p<0.05 *, p<0.01 **, p<0.001 ***.

To confirm the specific removal of cilia in the lung mesenchyme, we examined ciliogenesis in both lung tubules and surrounding mesenchyme at E12.5 by immunofluorescence of ARL13B. As expected, ciliation frequency in the lung tubules did not differ significantly between control and *Ift20^Dermo1cKO^* lungs (Fig. 3D). In contrast, the frequency of mesenchymal ciliation was significantly reduced in the *Ift20^Dermo1cKO^* lungs, with approximately 33% of mesenchymal cells ciliated in controls compared with 16% ciliation in *Ift20^Dermo1cKO^* mutant lungs (Fig. 3D). The relatively mild reduction in ciliation frequency in *Ift20^Dermo1cKO^* lungs at E12.5 suggests that *Ift20* removal is not efficient, which is consistent with an earlier report suggesting relatively late onset of *Dermo1Cre-*mediated recombination in lung mesenchyme (Paramore et al., 2024a; Paramore et al., 2024b).

To achieve more efficient early removal of cilia in lung mesenchyme, we generated a *Tbx4-rtTA;Tet-O-Cre;Ift20^flox/flox^* (*Ift20^Tbx4cKO^*) mouse line, in which Cre is specifically expressed in the pulmonary mesenchyme by E10.5 (Zhang et al., 2013). In contrast to *Ift20^Dermo1cKO^*, we found an almost complete loss of primary cilia in the *Ift20^Tbx4cKO^* lung mesenchyme by E13.5 when doxycycline-containing food was administered to the dam at E5.5 (Fig. 3E). Because of the near-complete loss of primary cilia specifically in the mesenchyme of *Ift20^Tbx4cKO^*, we expect a more severe developmental phenotype than that observed in the *Ift20^Dermo1cKO^* lung. Indeed, we found decreased epithelial branching and enlarged branch tips in *Ift20^Tbx4cKO^* lungs by E13.5, consistent with early disruption of branching morphogenesis (Fig. 3F-H). By E18.5, this phenotype had progressed to extensive dilation and cyst-like structures in the terminal saccular region, suggesting that loss of *Ift20* in the lung mesenchyme leads to a progressive branching and growth defect that is already detectable during the pseudoglandular stage and becomes increasingly severe through the saccular stage (Fig. 3F-H). Consistent with this phenotype, histological analysis confirmed that control lungs exhibited normal architecture at both stages. At E13.5, control lungs showed well-organized pseudoglandular morphology, with distinct, evenly distributed epithelial tubules surrounded by dense mesenchyme (Fig. 3I). In contrast, the *Ift20^Tbx4cKO^* lungs displayed fewer, irregularly shaped, and enlarged epithelial tubules compared with controls. By E18.5, control lungs had progressed to a mature saccular architecture, characterized by a dense, uniform network of small, evenly sized saccules separated by thin septa. In contrast, *Ift20^Tbx4cKO^* lungs showed dilated, irregularly shaped terminal sacs with sparse septa, reduced lobe size, and scalloped lobe contours (Fig. 3I). The lung-to-body weight ratio was also significantly reduced in *Ift20^Tbx4cKO^* compared with wild-type littermates at E18.5 (Fig. 3J). Taken together, these findings suggest that the mesenchymal cilia play an important role in proper lung development.

### Loss of mesenchymal cilia disrupts Hh signaling and the epithelial-mesenchymal crosstalk

During lung branching morphogenesis, SHH produced by the distal airway epithelium signals to the surrounding mesenchyme, where it promotes mesenchymal signaling programs that feed back to the epithelium to control branch growth and patterning (Herriges and Morrisey, 2014). In mammals, Hh signaling depends on primary cilia for signal reception, pathway activation and GLI transcription factor processing (Haycraft et al., 2007; Huangfu and Anderson, 2005; Liu et al., 2005; Rohatgi et al., 2007).

We therefore hypothesized that loss of mesenchymal primary cilia would impair the mesenchymal response to epithelial SHH, disrupt Hh signaling, and contribute to the branching phenotype observed in the *Ift20^Tbx4cKO^* lungs. To test this hypothesis, we examined *Shh* expression together with the Hh pathway target genes *Ptch1* and *Foxf1* by RNA in situ hybridization. As expected, at E13.5 *Shh* expression in the airway epithelium was unchanged in the *Ift20^Tbx4cKO^* lungs compared to the control (Fig. 4A). However, the expression of the Hh target genes *Ptch1* and *Foxf1* was markedly reduced in the *Ift20^Tbx4cKO^* lungs compared to the control, indicating that loss of mesenchymal cilia disrupted the Hh signaling pathway (Fig. 4A).

**Figure 4:**
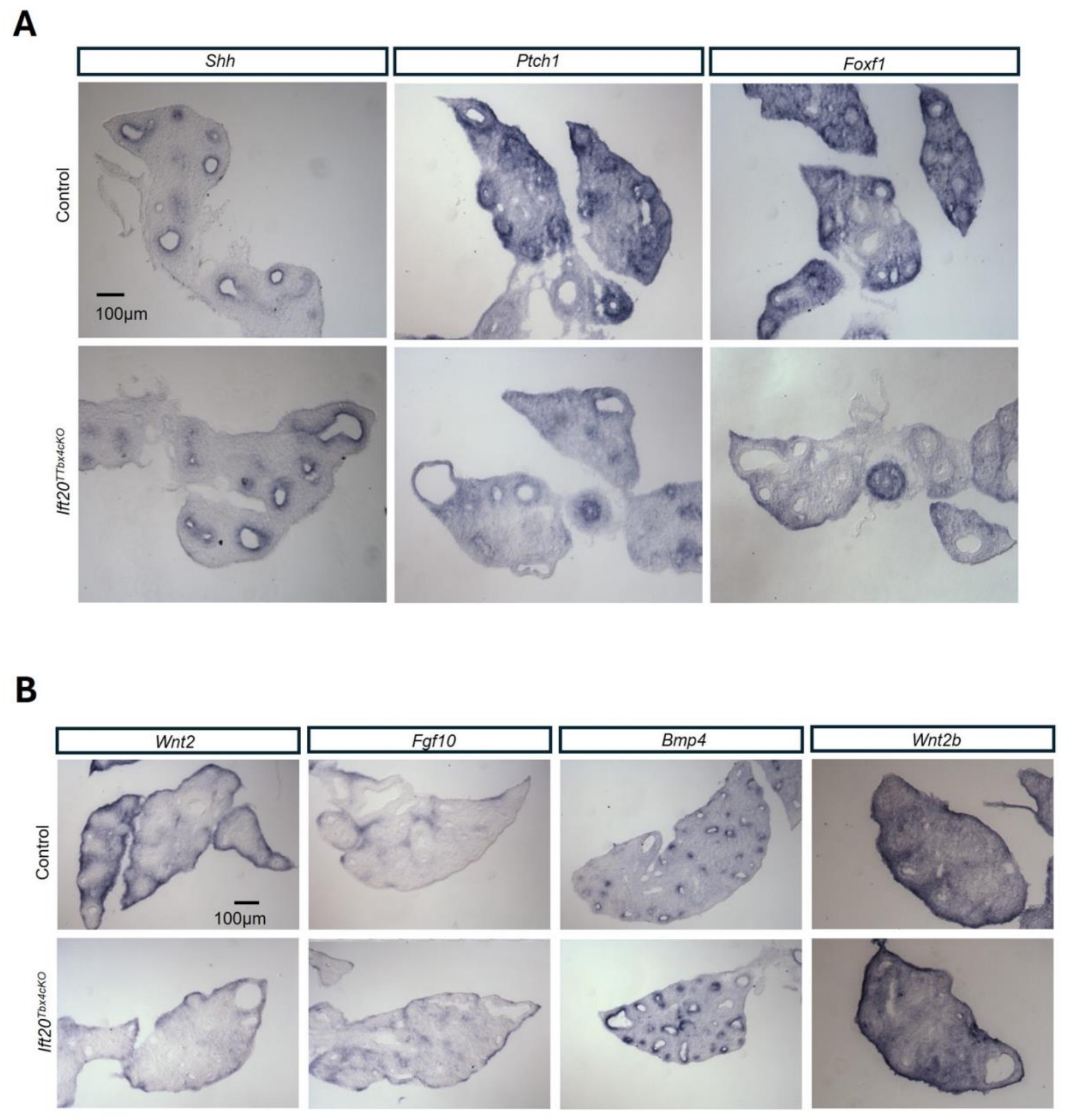
Loss of mesenchymal cilia disrupts Hh signaling and dysregulates signals that regulate branching morphogenesis. (A) RNA in situ hybridization of E13.5 control and *Ift20^Tbx4cKO^* lungs showing unchanged *Shh* expression, but significantly decreased expression of Hh targets *Ptch1* and *Foxf1*, indicating compromised Hh signaling. (B) RNA in situ hybridization of E13.5 control and *Ift20^Tbx4cKO^* lungs showing disrupted expression of *Fgf10*, *Wnt2*, and *Bmp4*.*Wnt2b* was also examined and showed no change.

SHH regulates the expression of other important signaling molecules, such as *Wnt2, Wnt2b, Bmp4*, and *Fgf10*, in the mesenchyme surrounding the airway epithelium (Bellusci et al., 1997b; Goss et al., 2009; Henderson et al., 1996). We thus examined the expression of these genes in the lung mesenchyme by RNA in situ hybridization at E13.5. In *Ift20^Tbx4cKO^* lungs, *Wnt2* expression in the mesenchyme was significantly reduced, *Fgf10* was expanded, and *Bmp4* expression at the distal epithelial tips was significantly increased, whereas the *Wnt2b* expression was unchanged (Fig. 4B). These findings suggest that loss of mesenchymal cilia disrupts the signaling cues that regulate branching morphogenesis, which may contribute to the abnormal branching, airway dilation, and cystic changes observed in the *Ift20^Tbx4cKO^* lungs.

### Loss of mesenchymal cilia alters cell proliferation and apoptosis in early lung development

To determine whether the distal airway dilation and reduced lung size observed following mesenchymal cilia loss were associated with changes in cell proliferation or survival, we examined phospho-histone H3 (PH3) and cleaved caspase-3 at both early and late embryonic stages. At E13.5, the percentage of PH3-positive nuclei was significantly reduced in both the mesenchymal and epithelial compartments of the *Ift20^Tbx4cKO^* lungs compared with controls (Fig. 5A). In contrast, no significant difference in proliferation was observed in either compartment at E18.5 (Fig. 5B), indicating that the proliferative defect was most evident during early lung development, and that reduced proliferation itself does not account for the terminal sac dilation observed at later stages. We next assessed apoptosis using cleaved caspase-3 staining. At E13.5, mesenchymal cilia deletion resulted in a significant increase in cleaved caspase-3-positive cells within the mesenchyme, whereas no significant change was detected in the epithelium (Fig. 5C). By E18.5, apoptosis was not significantly different between control and mutant lungs in either compartment (Fig. 5D). Together, these findings indicate that loss of mesenchymal cilia causes an early, transient reduction in cell proliferation accompanied by increased mesenchymal apoptosis, rather than a sustained defect in cell turnover. Notably, epithelial proliferation was also reduced at E13.5 despite cilia removal being restricted to the *Tbx4*-expressing mesenchyme in these *Ift20^Tbx4cKO^* lungs, indicating that mesenchymal cilia loss exerts a non-cell-autonomous effect on epithelial growth (Fig. 3E). This early, transient reduction in proliferation coincides temporally with disruption of Hh signaling and of *Wnt2, Fgf10*, and *Bmp4* signals in the *Ift20^Tbx4cKO^* lungs, consistent with a model in which disrupted mesenchymal-epithelial communication limits both mesenchymal and epithelial growth during early lung development, with structural consequences, including saccular dilation, becoming apparent only later in gestation

**Figure 5:**
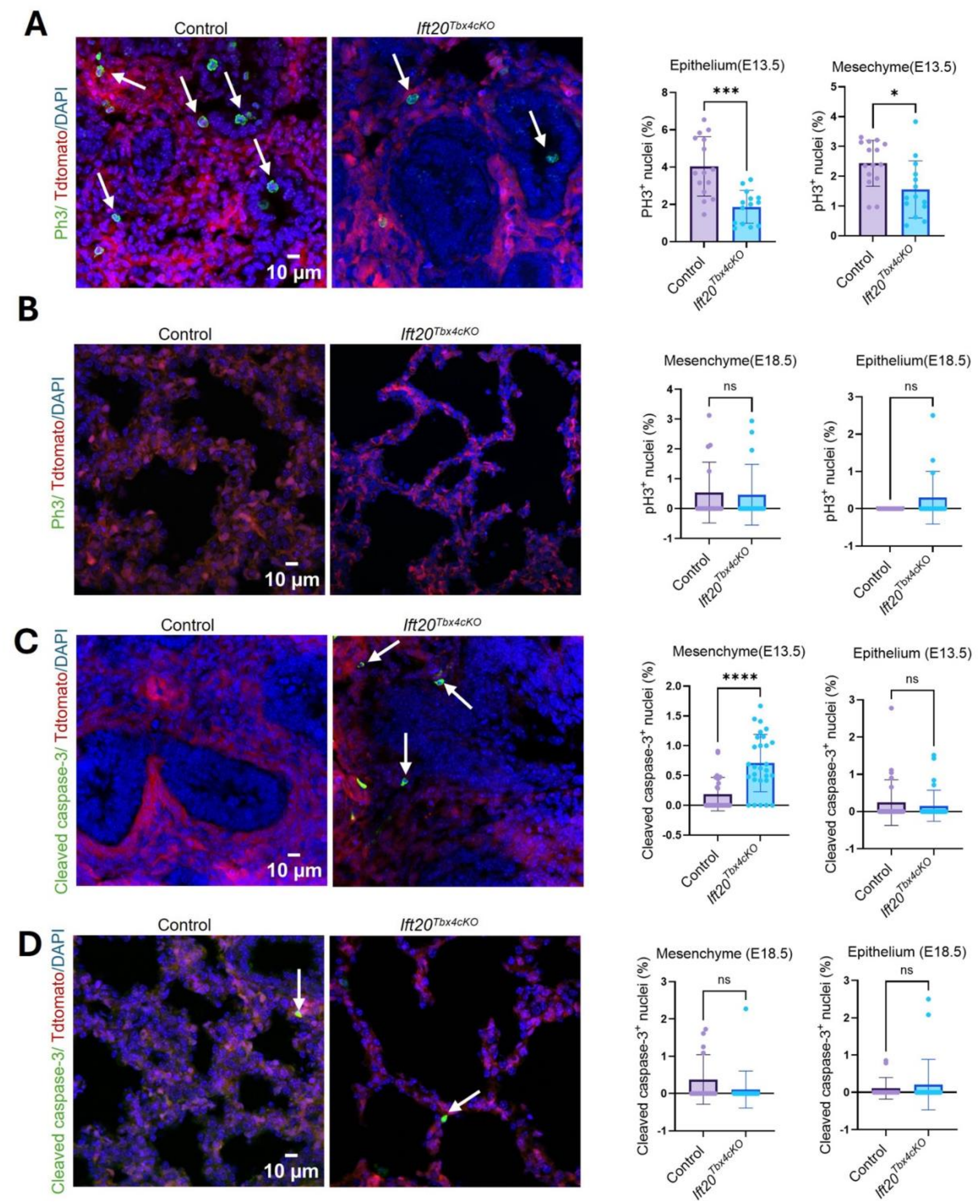
Loss of mesenchymal cilia disrupts cell proliferation and apoptosis during embryonic lung development. (A and B) Immunofluorescence images (left) and quantification (right) of the phospho-histone H3 (pH3)-positive epithelial and mesenchymal cells in E13.5 and E18.5 control and *Ift20^Tbx4cKO^* lungs. Nuclei were marked with DAPI (blue), and lung mesenchyme was labelled with tdTomato (red). n= 3 lungs per group. (C and D) immunofluorescence images (left) and quantification (right) of the cleaved caspase-3-positive epithelial and mesenchymal cells in E13.5 and E18.5 control and *Ift20^Tbx4cKO^* lungs. Nuclei were shown with DAPI (blue), and lung mesenchyme was labelled with tdTomato (red). n= 3 lungs per group.

### Loss of mesenchymal cilia results in compromised airway smooth muscle differentiation

To better understand the cellular mechanisms by which mesenchymal cilia regulate lung morphogenesis, we assessed their cell-autonomous effect on mesenchymal differentiation by examining smooth muscle differentiation using alpha-smooth muscle actin (α-SMA) immunofluorescence. α-SMA is expressed in airway smooth muscle cells, which wrap around the proximal airways and extend distally along the epithelial stalk toward branch tips (Goodwin et al., 2019; Kim et al., 2015; Kumar et al., 2014). Consistent with this, α-SMA staining lined the airway epithelium and extended along the stalks of growing lung buds in E13.5 control lungs. In contrast, α-SMA expression is greatly reduced in E13.5 *Ift20^Tbx4cKO^* lungs (Fig. 6A). By E18.5, as the airway tree matures, this α-SMA+ smooth muscle layer is maintained around the proximal conducting airways, while vascular smooth muscle differentiates around pulmonary vessels (Fig. 6B). In contrast, airway α-SMA expression was markedly reduced in *Ift20^Tbx4cKO^* lungs compared with controls, whereas vascular α-SMA staining appeared unaffected (Fig. 6B), indicating that mesenchymal cilia are required for airway, but not vascular, smooth muscle differentiation.

**Figure 6:**
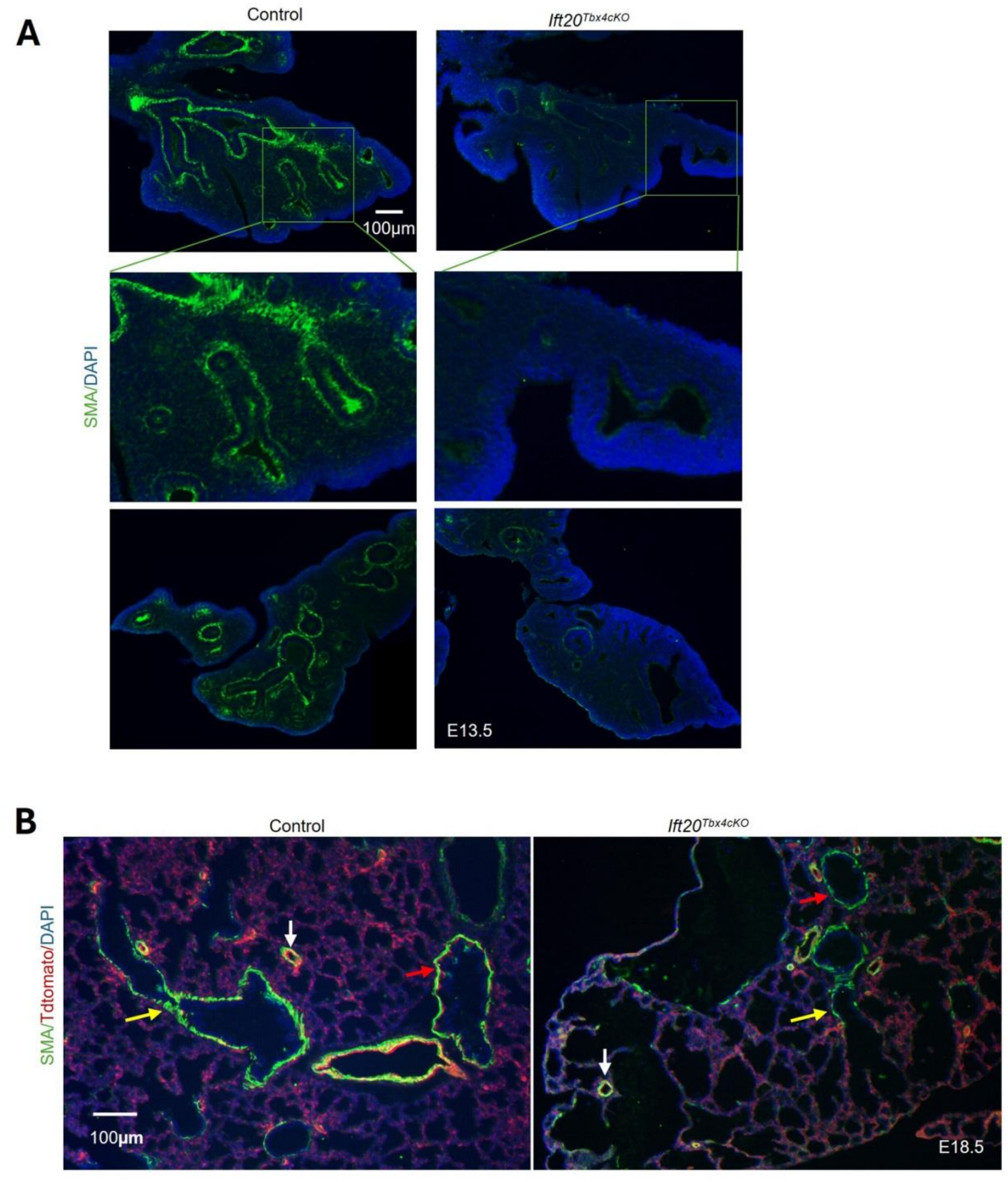
Loss of the mesenchymal cilia impairs smooth muscle differentiation. Immunofluorescence images of lung sections from control and *Ift20^Tbx4cKO^* stained with α-smooth muscle actin (α-SMA). (A) At E13.5, *Ift20^Tbx4cKO^* lungs exhibited reduced α-SMA expression, indicating impaired smooth muscle differentiation. (B) At E18.5, α-SMA expression was reduced in cells adjacent to both proximal and distal airways of *Ift20^Tbx4cKO^* lungs, whereas vascular smooth muscle was not affected. Red arrows indicate proximal airway; yellow arrowheads indicate distal airway; white arrows indicate blood vessels. Nuclei in A and B were shown with DAPI (blue), and in B, lung mesenchyme was labelled with tdTomato (red)

### Loss of mesenchymal cilia impairs epithelial differentiation and maturation

We then investigated the non-cell-autonomous roles of mesenchymal cilia in epithelial patterning and differentiation. During branching morphogenesis, the developing lung epithelium begins to develop its cell lineages along the proximal-distal axis. The proximal epithelial cells are marked by *Sox2* and serve as progenitors for neuroendocrine cells, ciliated epithelial cells, and club cells in the bronchi/bronchioles, while distal epithelial cells are marked by *Sox9* and *Id2* and contribute to the alveolar lineag*e* (Herriges and Morrisey, 2014). Because proper proximal-distal patterning is essential for airway formation, we examined expression of *Sox2* and *Sox9* to determine whether the loss of mesenchymal cilia alters epithelial progenitor specification. At E13.5, both *Sox2* and *Sox9* were expressed normally in *Ift20^Tbx4cko^* lungs compared with controls, indicating that initial epithelial patterning proceeds relatively normally (Fig. 7A).

**Figure 7:**
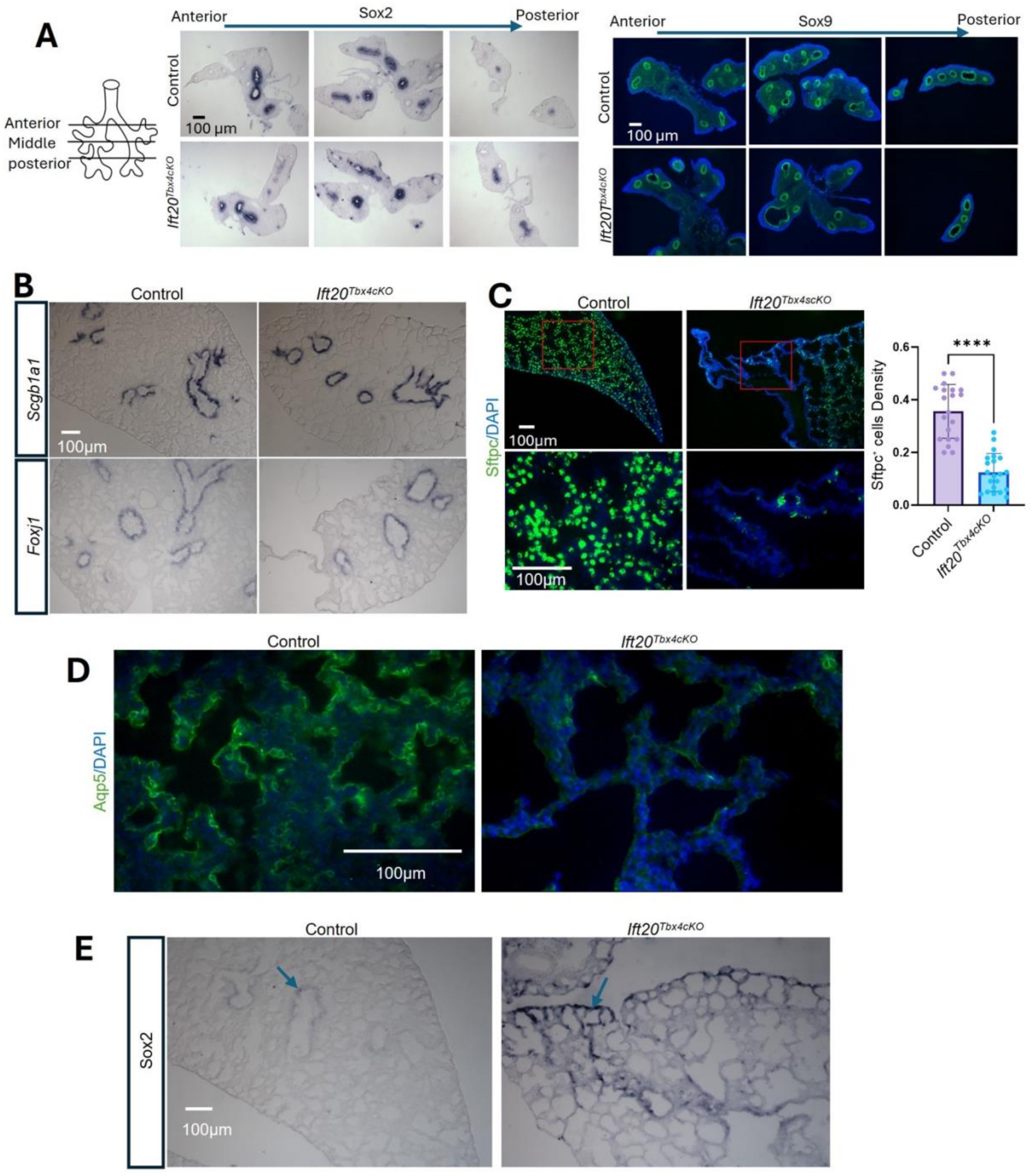
Loss of mesenchymal cilia impairs epithelial differentiation in the lung. (A) RNA in situ hybridization (left) and immunofluorescence (right) images of lung sections from E13.5 control and *Ift20^Tbx4cKO^* embryos, showing the expression of *Sox2*, which marks proximal epithelial cells, and *Sox9* (green), which marks distal epithelial cells. (B) RNA in situ hybridization of E18.5 control and *Ift20^Tbx4cKO^* lungs showing differentiation of proximal airway epithelial cells (including *Scgb1a1*-positive Club cells and *Scgb1a1*-positive multiciliated airway epithelial cells). (C and D) Immunofluorescence of E18.5 control and *Ift20^Tbx4cKO^* lungs showing differentiation of distal airway epithelial cells, including *Sftpc*-positive type 2 alveolar epithelial cells (Green) and Aqp5-positive type 1 alveolar epithelial cells (green). Quantification showed a significant decrease of *Sftpc*-positive cells in *Ift20^Tbx4cKO^* lungs compared with control lungs. Nuclei were shown with DAPI (blue). (E) RNA in situ hybridization of E18.5 control and *Ift20^Tbx4cKO^* lungs showing ectopic expression of *Sox2* in the distal saccular region in *Ift20^Tbx4cKO^* lungs. All Statistical analyses were performed using Student’s t-test. Significance levels: p>0.05 not significant (ns), p<0.05 *, p<0.01 **, p<0.001 ***.

To determine whether mesenchymal cilia loss affects epithelial cell differentiation along the proximal-distal axis, we first examined the proximal airway markers *Scgb1a1* (club cells) and *Foxj1* (multiciliated cells) at E18.5. *Scgb1a1* and *Foxj1* expression remained relatively normal in *Ift20^Tbx4cKO^* lungs compared to controls (Fig. 7B), indicating that mesenchymal cilia loss does not impair proximal airway epithelial cell identity. We next examined markers of distal alveolar epithelial cell differentiation, surfactant protein C (SFTPC) and aquaporin 5 (AQP5), markers AT2 and AT1 cells, respectively. In E18.5 control lungs, *Sftpc+* cells were abundant and densely distributed throughout the distal lung parenchyma. In contrast, *Ift20^Tbx4cKO^* lungs showed a marked reduction in *Sftpc+* cell density, with sparse, scattered *Sftpc+* cells lining the dilated saccules, indicating impaired AT2 cell differentiation (Fig.7C). Similarly, control lungs displayed continuous, well-organized AQP5 staining lining the thin walls of the saccular airspaces (Fig. 7D). In *Ift20^Tbx4cKO^* lungs, AQP5 staining was discontinuous and patchy, with thicker, more cellular septa and a less distinct epithelial lining, suggesting disrupted AT1 cell differentiation (Fig. 7D). Together, these findings indicate that loss of mesenchymal cilia impairs distal epithelial differentiation while proximal airway epithelial cell identity remains preserved, further supporting a non-cell-autonomous role for mesenchymal cilia in promoting distal epithelial maturation in late embryonic lung development. Most strikingly, we observed ectopic *Sox2* expression in the dilated distal epithelial regions at E18.5, suggesting that the cystic epithelium failed to differentiate properly and reverted to a more primitive state (Fig. 7E). Previous studies have shown that *Sox2* is normally downregulated in distal branching regions, and ectopic *Sox2* expression in these regions can lead to abnormal branching and cystic lung lesions (Gontan et al., 2008; Ochieng et al., 2014). This suggests that loss of mesenchymal cilia may prevent proper *Sox2* downregulation, contributing to the cystic phenotype. Together, these findings show that mesenchymal cilia are essential not just for branching, but also for proper epithelial maturation and differentiation at later stages of lung development.

### Removal of primary cilia from the lung epithelium does not affect lung development

Morphogenesis of tubular organs is regulated not only by biochemical signaling pathways but also by mechanical cues generated within the developing tissue. In renal epithelial cells, cilia-dependent polycystin signaling mediates responses to luminal fluid flow, and the disruption of this mechanosensory pathway is associated with abnormal kidney tubule morphogenesis (Avasthi et al., 2017; Nauli et al., 2003; Pazour et al., 2020; Praetorius and Spring, 2003; Vasileva et al., 2021). In the embryonic lung, mechanical force also contributes to tubulogenesis. Fluid flow within developing lung tubules generates shear stress that has been proposed to promote the directional epithelial growth, while also pressure across the tubular wall can also influence lung morphogenesis (Conrad et al., 2021; Jaslove et al., 2022). As in renal epithelial cells, primary cilia are present on the apical surface of the lung epithelial cells (Zeng et al., 2024), suggesting that they may similarly convert luminal mechanical forces into cellular responses during lung tubulogenesis. We therefore hypothesized the epithelial cilia may sense mechanical stimuli to regulate normal lung growth and branching.

To investigate the specific roles of the cilia in the lung tubule epithelium, we generated a *ShhGFPCre; Ift20^flox/flox^* (epithelial conditional knockout, *Ift20^epicKO^*) mouse line, in which Cre drives recombination in the epithelial lung tubule cells (Harfe et al., 2004). Examination of lung morphology at both early and late stages revealed that *Ift20^epicKO^* lungs were indistinguishable from controls (Fig. 8A). The lung-to-body weight ratio at E18.5 was not significantly different between *Ift20^epicKO^* and the control (Fig. 8B). Histological analysis also showed no obvious defect in the *Ift20^epicKO^* lung architecture compared to the control (Fig. 8C). To determine whether the absence of a developmental phenotype in *Ift20^epicKO^* lungs could be explained by inefficient removal of cilia by the *ShhGFPCre* driver, we examined cilia density by ARL13B immunostaining. At E12.5, control lungs showed abundant ARL13B-positive cilia in both the epithelium and surrounding mesenchyme (Fig. 8D). In *Ift20^epicKO^* lungs, mesenchymal cilia were unchanged, but the epithelial cilia were almost completely lost, confirming efficient removal of primary cilia from the epithelial compartment (Fig. 8D). Taken together, our data indicate that the epithelial cilia are dispensable for mouse embryonic lung development.

**Figure 8:**
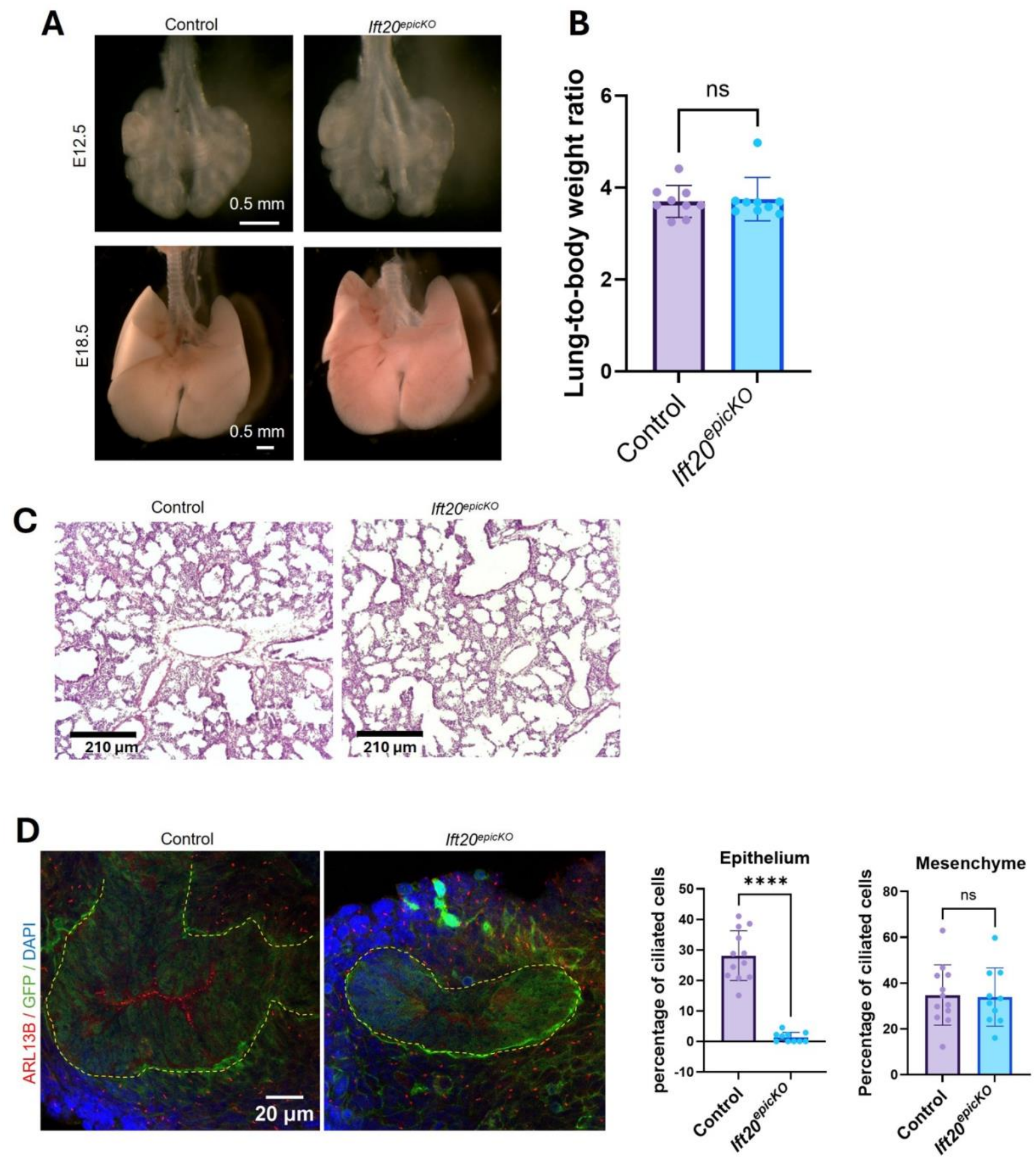
Cilia removal from lung tubules does not affect lung development. (A) Dark-field images of E12.5 and E18.5 control and *Ift20^epicKO^* lungs. The number of lungs analyzed was: E12.5, n = 19 control and 5 *Ift20^epicKO^*; E18.5, n = 22 control and 9 *Ift20^epicKO^*. (B) The lung-to-body weight ratio of control and *Ift20^epicKO^* at E18.5. n = 9 lungs per group (C) H&E-stained lung sections of E18.5 control and *Ift20^epicKO^*. (D) Immunofluorescence images and quantification of E12.5 control and *Ift20^epicKO^ lungs*, stained for ARL13B (red) to visualize primary cilia. Nuclei were shown with DAPI (blue), and lung tubules were labelled with GFP. n= 6 control and 5 *Ift20^epicKO^* lungs. The yellow dotted line outlines the lung tubules. All Statistical analyses were performed using Student’s t-test. Significance levels: p>0.05 not significant (ns), p<0.05 *, p<0.01 **, p<0.001 ***.

## Discussion

Our study provides strong in vivo evidence for an early requirement of the primary cilia in lung initiation, and a later, mesenchyme-specific role in branching morphogenesis and cellular differentiation. These findings provide new insights into the mechanisms governing lung development and establish a paradigm for how mesenchymal and epithelial cells communicate through cilia-dependent Hh signaling to regulate this process. Notably, global loss of primary cilia resulted in lung agenesis, whereas mesenchyme-specific loss led to lung hypoplasia and cystic malformation, phenotypes that parallel the clinical spectrum of congenital lung malformations. These findings suggest that disruption of cilia-dependent Hh signaling at distinct developmental stages and within distinct tissue compartments may contribute to the diverse clinical presentations of CLMs Our data show that loss of cilia throughout all embryonic tissues in *Ift20^−/−^* and *Ift88^−/−^* embryos resulted in failure to induce NKX2.1+ respiratory progenitors at E9.5 and complete lung agenesis, indicating that cilia are required for induction of the NKX2.1+ respiratory domain. Disruption of Hh signaling and downstream mesenchymal expression of *Wnt2, Wnt2b*, and *Bmp4* suggests that primary cilia are required to induce *Wnt2*, *Wnt2b*, and *Bmp4* expression in the foregut mesoderm, which in turn induces expression of the NKX2.1+ respiratory domain in the ventral foregut endoderm (Rankin et al., 2016). This is consistent with the established requirement of primary cilia for Hh responsiveness and GLI processing (Haycraft et al., 2005; Liu et al., 2005; Rohatgi et al., 2007). Notably, this phenotype closely resembles that of *Gli2^−/−^;Gli3^−/−^* and *Wnt2^−/−^*;*Wnt2b^−/−^* double mutant mice, which also fail to initiate respiratory fate, further supporting a model in which primary cilia act by regulating GLI activities and their target genes during early lung specification (Goss et al., 2009; Motoyama et al., 1998). These findings provide mechanistic insights into the role of primary cilia in coordinating foregut endoderm–mesenchyme crosstalk required for Nkx2-1+ respiratory induction.

Our data show that mesenchymal cilia are essential for lung development. Ablating *Ift20* with a mesenchyme-specific *Dermo1Cre driver* resulted in a moderate reduction of cilia in both E12.5 and E16.5 lung mesenchyme, and smaller lungs with scalloped, cauliflower-like lobe margins at E18.5. In contrast, nearly all mesenchymal cilia were eliminated by E13.5, and dilated, cystic terminal airways were observed in E18.5 lungs when *Ift20* was ablated using a *Tbx4-rtTA;Tet-O-Cre* driver. The differences in cilia removal efficiency and severity of lung morphogenetic defects may reflect differences in the timing and recombination efficiency of the two *Cre* drivers. Indeed, a previous report using mT/mG Cre-reporter showed that, with early doxycycline induction, *Tbx4-rtTA;Tet-O-Cre* induced robust recombination throughout the lung mesenchyme by E10.5 (Zhang et al., 2013). In contrast, although *Dermo1-Cre* targets mesenchymal populations both within and outside the lung, it appeared less efficient in inducing recombination in the lung mesenchyme than *Tbx4-rtTA;Tet-O-Cre*.

Our findings identify impaired cilia-dependent Hh signaling as a major mechanism underlying the lung morphogenetic defects caused by mesenchymal loss of *Ift20*. In *Ift20^Tbx4cKO^* lungs, epithelial *Shh* expression was preserved, whereas the mesenchymal expression of Hh target genes *Ptch1* and *Foxf1* was markedly reduced, indicating that loss of mesenchymal cilia compromises the ability of the mesenchyme to transduce the SHH signal without affecting ligand production. Interestingly, lung-specific ablation of *Shh* leads to similar distal dilation of the respiratory epithelium (Miller et al., 2004). Our previous study of *Intu* mutant lung explants also indicated that cilia were essential for SHH-induced tubulogenesis and for preventing cyst formation (Zeng et al., 2024). Together, these findings suggest that primary cilia are required within the lung mesenchyme to transduce Hh signaling and thereby coordinate the epithelial–mesenchymal interactions necessary for lung growth and branching morphogenesis.

In addition to Hh signaling, lung growth and branching morphogenesis depend on several other signaling molecules, including *Fgf10*, *Bmp4*, *Wnt2*, and *Wnt2b* (Bellusci et al., 1997b; Bellusci et al., 1996; Goss et al., 2009). Interestingly, we found that loss of mesenchymal cilia led to alterations in the expression patterns of these signaling molecules in *Ift20^Tbx4cKO^* lungs. *Fgf10* expression was expanded, *Wnt2* expression was reduced, whereas *Bmp4* expression was increased. These observations are consistent with previous reports that Hh signaling restricts the spatial domain of mesenchymal *Fgf10* and *Bmp4* expression, and loss of *Shh* results in expanded, widespread *Fgf10* expression and altered *Bmp4* and *Wnt2* expression (Bellusci et al., 1997a; Pepicelli et al., 1998). Importantly, excessive FGF10 signaling induces cyst-like expansion of the lung epithelium, while epithelial overexpression of *Bmp4* produces distended terminal buds and impaired branching (Bellusci et al., 1997b; Bellusci et al., 1996). Furthermore, loss of *Wnt2* results in lung hypoplasia (Goss et al., 2009). These findings raise the possibility that the expanded *Fgf10*, increased *Bmp4*, and reduced *Wnt2* expression collectively contribute to the abnormal growth and branching in *Ift20^Tbx4cKO^* mutant lungs. Taken together, our data suggest that disruption of cilia-dependent Hh signaling in the mesenchyme alters multiple signaling pathways and thereby compromises epithelial–mesenchymal communication required for normal lung morphogenesis.

At the cellular level, we found that loss of mesenchymal cilia reduced proliferation in both the epithelium and mesenchyme and increased mesenchymal apoptosis at E13.5. By E18.5, no significant differences in proliferation or apoptosis were detected in either compartment, suggesting that these cellular effects might be stage specific. Nevertheless, early reductions in proliferation and mesenchymal survival suggest that mesenchymal cilia are required for the growth and the survival of these cells. Reduced epithelial proliferation following mesenchymal cilia deletion also supports a non-cell-autonomous effect, potentially involving altered growth signals from the mesenchyme to the epithelium that may disrupt lung tubule growth and branching, contributing to the dilated, cystic terminal airways observed at E18.5. Together, these findings suggest that mesenchymal cilia support early growth in both compartments and that their loss may have lasting consequences for lung architecture. Importantly, *Foxf1*, encoding a Hh-responsive transcription factor with an established role in pulmonary mesenchymal growth and survival, was markedly reduced in *Ift20^Tbx4cKO^* lungs (Ustiyan et al., 2018). Thus, impaired cilia-dependent Hh signaling leading to reduced *Foxf1* expression may contribute to the decreased mesenchymal proliferation and increased apoptosis observed at E13.5. Notably, these differences were no longer significant at E18.5, suggesting that disruption of mesenchymal cilia produces an early developmental growth defect whose structural consequences persist.

Mesenchymal cilia were also required for proper differentiation of the airway smooth muscle. Airway smooth muscle, assessed by α-SMA expression, was markedly reduced in *Ift20^Tbx4cKO^* lungs. In contrast, vascular smooth muscle differentiation remained unaffected, suggesting that loss of mesenchymal cilia preferentially affects the airway smooth muscle lineage. Previous studies using embryonic lung explants, mesenchymal manipulation, and microfluidic approaches suggested that airway smooth muscles contributed to shaping developing lung branches and promoting epithelial bifurcations (Jaslove et al., 2022; Kim et al., 2015; Nelson et al., 2017; Young et al., 2020). In *Ift20^Tbx4cKO^* lungs, reduced airway smooth muscle differentiation was associated with severe defects in lung growth and branching morphogenesis, suggesting that the impaired smooth muscle differentiation may contribute to the *Ift20^Tbx4cKO^* lung defects. However, this may not fully account for the severity of the phenotype, as it was reported that disrupting airway smooth muscle differentiation by ablating *Myocd* in the pulmonary mesenchyme did not lead to abnormal airway branching (Young et al., 2020). Therefore, the lung defects in *Ift20^Tbx4cKO^* likely reflect combined consequences of disrupting Hh signaling and other signaling programs, in addition to impaired smooth muscle differentiation

In addition to mesenchymal defects, loss of mesenchymal cilia also disrupted epithelial differentiation. At E13.5, the proximal–distal patterning markers *Sox2* and *Sox9* were largely preserved, indicating that early epithelial regional specification occurred relatively normally. At later stages, however, *Sox2* became ectopically expressed in the distal airway, with a marked reduction in *Sftpc*-positive AT2 cells and reduced staining of the *Aqp5*-positive AT1 cells. In contrast, the proximal airway markers *Scgb1a1* and *Foxj1* were unchanged. These findings suggest that mesenchymal cilia are not essential for the initial establishment of proximal–distal epithelial identity but are required to support late proximal distal patterning and subsequent distal epithelial differentiation and maturation.

Branching morphogenesis is regulated not only by biochemical signaling pathways but also by mechanical forces generated within developing tissues (Conrad et al., 2021; Goodwin and Nelson, 2020; Jaslove et al., 2022; Navis and Nelson, 2016). Primary cilia have been proposed to function as mechanosensory organelles that allow lumen-facing lung epithelial cells in developing lung tubules to detect fluid-generated forces (Conrad et al., 2021). If the airway primary cilia had played this hypothesized flow-sensing role, we would have observed defects in lung tubulogenesis following airway epithelia-specific cilia loss. On the contrary, we observed no morphological difference between control lungs and those with lung epithelium-specific cilia loss (*Ift20^epicKO^*), at both E12.5 and E18.5. This lack of morphogenic defects is not due to inefficient loss of cilia as we found complete loss of cilia in the airway epithelium of *Ift20^epicKO^* as early as E12.5. Thus, although previous studies clearly showed important contributions of mechanical forces to shaping the developing airway epithelium, our findings suggest that epithelial primary cilia do not play an essential role in sensing these forces.

In summary, this study establishes primary cilia as essential regulators of lung development from early specification through late distal morphogenesis. We show that global loss of cilia disrupts Hh-dependent signaling and prevents lung initiation. Furthermore, mesenchyme-specific loss of *Ift20* impaired Hh signaling, altered key branching programs, and disrupted growth, survival, smooth muscle differentiation, and distal epithelial maturation. Collectively, these findings identify primary cilia as a critical signaling platform that coordinates epithelial–mesenchymal interactions required for normal lung development.

## Materials and Methods

### Mouse lines, Breeding, and genotyping

All animal procedures were approved by the Institutional Animal Care and Use Committee (IACUC) of Pennsylvania State University under protocol #PRAMS201745676. Mice were housed under a 12 h light/dark cycle with ad libitum access to food and water. For all staged embryos, the day a vaginal plug was detected was designated embryonic day E0.5. All mice were bred in a mixed (between C57BL/6J and C3H/HeN) genetic background and genotyped according to published protocols.

#### *Ift20* and *Ift88* null mutant mouse models

Mice homozygous for the *Ift20* floxed allele (*Ift20^ᶠˡᵒˣ/ᶠˡᵒˣ^*), originally described by (Jonassen et al., 2008), were obtained from The Jackson Laboratory and crossed with *EIIa-Cre* mice to generate a null allele. Heterozygous *Ift20⁺^/⁻^* offspring were then intercrossed to obtain *Ift20^−/−^* embryos. *Ift88* null mice (*Ift88^−/−^*) have been previously described by (Murcia et al., 2000).

#### Mesenchymal-specific conditional knockout mouse model

*Dermo1-Cre; Ift20^flox/flox^* embryos (hereafter *Ift20^Dermo1cKO^*) were generated to conditionally delete *Ift20* from the pulmonary mesenchyme (Yu et al., 2003), with Cre-negative littermates serving as controls. *Tbx4-rtTA;TetO-Cre;Ift20^flox/flox^;Ai9* embryos (hereafter *Ift20^Tbx4cKO^*) were generated for inducible deletion of *Ift20* from the pulmonary mesenchyme (Zhang et al., 2013). To induce *Ift20* deletion, pregnant dams were fed doxycycline-containing food (Inotiv, 625mg/kg) starting E5.5. *Tbx4-rtTA;Tet-O-Cre; Ift20^flox/+^;Ai9* embryos served as controls.

#### Epithelial-specific conditional knockout mouse model

*Shh-GFPCre;Ift20^flox/flox^* embryos (hereafter *Ift20^epicKO^*) were generated to selectively delete *Ift20* from the pulmonary tubules (Harfe et al., 2004), with Cre-negative littermates serving as controls.

### Immunofluorescence analyses in cryosections

Embryonic lungs were dissected in ice-cold phosphate-buffered saline (PBS) and fixed in 4% paraformaldehyde (PFA) at 4°C for 1 h. Lungs were then washed in PBS, cryoprotected in 30% sucrose in PBS, and embedded in OCT compound (Tissue-Tek). Frozen sections were cut at 10 µm thickness. The sections were permeabilized in PBS containing 0.1% Triton X-100 (PBST), followed by incubation with primary antibodies overnight at 4°C. Sections were then washed in PBST and incubated with secondary antibodies for 1 h at room temperature. After final washes, sections were mounted with VECTASHIELD with DAPI and imaged using a Nikon E600 microscope and Zeiss LSM880 Confocal. Antibodies used in this assay were: FOXA2 (4C7, 1:25, deposited to the DSHB by T.M. Jessell and S. Brenner-Morton, Columbia University, NY, USA), Aqp5 (20334-1-AP,1:300, Proteintech), Cleaved Caspase-3 (Asp175) (Cat #: 9661, 1:300, Cell Signaling), Digoxigenin, AP-conjugated Fab fragment (11093274910, 1:2500, Roche), Histone H3, phospho- (Ser10)(1:600, 9701S, Cell Signaling), Ki-67(1/:200, NBP2-19012, Novus Biologicals through VWR), NKX2.1(1:500,2044-1, Epitomics), SFTPC (1:200, 10774-1-AP, Proteintech), SMA (1:1000, A2547, Sigma), ARL13B(1:1000, Tamara Caspary, Emory University), AlexaFluor488-coupled anti-IgG (1:250, A11001 and A11008, Invitrogen) and Cy3-coupled anti-IgG (1:250, 111-165-003 and 115-165-003, Jackson ImmunoResearch).

### Histology

Embryonic lungs were dissected in ice-cold PBS and fixed in 4% PFA at 4°C for 1 h. Samples were then washed in PBS, cryoprotected in 30% sucrose in PBS, embedded in OCT compound, and cryosectioned at 10 µm. Sections were stained with Hematoxylin and Eosin (H&E), and images were acquired using an ECHO Revolve microscope.

### RNA in situ hybridization

RNA in situ hybridization on cryosections was performed as described previously (Liu and Liu, 2013, 2019). Briefly, sections were treated with proteinase K, acetylated with acetic anhydride, and hybridized with digoxigenin (DIG)-labeled antisense RNA probes. After stringent washing, sections were incubated with alkaline phosphatase-conjugated anti-DIG antibody, and signals were developed using BM purple (Roche). The antisense RNA probes were produced by in vitro transcription. Primers used for riboprobe synthesis were: Wnt2b, 5′-TGGCGCCCCGTAGAAC-3′ and 5′-ACTCCTGCTGACGAGATAGC-3′. Foxj1, 5′-CAGCTGGGGATGTCCTCATA-3′ and 5′-CACGTGGAGGGTAGATTCAG-3′. Scgb1a1,5′-ACAATCACTGTGGTCATGCT-3′ and 5′-AGGTGAGATGCTCGCAGTTTA-3′. Foxf1, 5′-GGAGGTATAACCCGTCAGCA-3′ and 5′-ACTGAGAGGGCAGAGCTACG-3′. Wnt2, 5′-CATGGACAGCTGCGAAGTTA-3′ and 5′-GATCATCCATTCCCCTTTCA-3′.

### Quantitative analyses

Primary cilia were quantified from ARL13B immunofluorescence images acquired using a Zeiss LSM880 confocal microscope. Cell proliferation and apoptosis were assessed by quantifying pH3-positive and cleaved Caspase-3-positive cells, respectively, in the epithelial and mesenchymal compartments using a Zeiss LSM880 confocal microscope. Branching tip number and branching tip area were quantified from dark-field images acquired using an ECHO Revolve microscope. For branching tip area, each airway tip was outlined using a freehand trace in Fiji/ImageJ, and the enclosed area was measured. SFTPC-positive epithelial cells were quantified from fluorescence images acquired using a Nikon E600 microscope. Quantification was performed using Fiji/ImageJ, and the number of biological replicates for each analysis is indicated in the corresponding figure legends.

### Statistical analysis

Quantitative data are presented as mean ± SD. Statistical analyses were performed using GraphPad Prism version 11.1.0. Comparisons between two groups were performed using a two-tailed, unpaired Student’s t-test. Statistical significance was defined as follows: P > 0.05, not significant (ns); P < 0.05, *; P < 0.01, **; and P < 0.001, ***.

## Acknowledgement

We thank Drs. Sun and Shi for sharing the *Tbx4-rtTA;Tet-O-Cre* mice, Dr. Murcia for sharing the *Ift88* null mice, Dr. Ornitz for sharing the *Dermo1-Cre* mice, Drs. Scott and Joyner for sharing RNA probe for *Ptch1, Gli1* and *Shh*. This research is supported by NIH (R03HD102462), Penn State University, and an Egyptian government scholarship for S.A..

## Notes

### Competing Interest Statement

The authors have declared no competing interest.

## References

1. Abbey, P., Narula, M. K., and Anand, R. (2014). Congenital malformations and developmental anomalies of the lung. Current Radiology Reports 2, 71.

2. Anvarian, Z., Mykytyn, K., Mukhopadhyay, S., Pedersen, L. B., and Christensen, S. T. (2019). Cellular signalling by primary cilia in development, organ function and disease. Nature Reviews Nephrology 15, 199–219.

3. Avasthi, P., Maser, R. L., and Tran, P. V. (2017). Primary cilia in cystic kidney disease. Kidney Development and Disease, 281–321.

4. Bellusci, S., Furuta, Y., Rush, M. G., Henderson, R., Winnier, G., and Hogan, B. L. (1997a). Involvement of Sonic hedgehog (Shh) in mouse embryonic lung growth and morphogenesis. Development 124, 53–63.

5. Bellusci, S., Grindley, J., Emoto, H., Itoh, N., and Hogan, B. L. (1997b). Fibroblast growth factor 10 (FGF10) and branching morphogenesis in the embryonic mouse lung. Development 124, 4867–4878.

6. Bellusci, S., Henderson, R., Winnier, G., Oikawa, T., and Hogan, B. L. (1996). Evidence from normal expression and targeted misexpression that bone morphogenetic protein-4 (Bmp-4) plays a role in mouse embryonic lung morphogenesis. Development 122, 1693–1702.

7. Briscoe, J., and Thérond, P. P. (2013). The mechanisms of Hedgehog signalling and its roles in development and disease. Nature reviews Molecular cell biology 14, 416–429.

8. Chen, H., Zhuang, F., Liu, Y.-H., Xu, B., del Moral, P., Deng, W., Chai, Y., Kolb, M., Gauldie, J., and Warburton, D. (2008). TGF-β receptor II in epithelia versus mesenchyme plays distinct roles in the developing lung. European Respiratory Journal 32, 285–295.

9. Chuang, P.-T., Kawcak, T. N., and McMahon, A. P. (2003). Feedback control of mammalian Hedgehog signaling by the Hedgehog-binding protein, Hip1, modulates Fgf signaling during branching morphogenesis of the lung. Genes & development 17, 342–347.

10. Conrad, L., Runser, S. V. M., Fernando Gómez, H., Lang, C. M., Dumond, M. S., Sapala, A., Schaumann, L., Michos, O., Vetter, R., and Iber, D. (2021). The biomechanical basis of biased epithelial tube elongation in lung and kidney development. Development 148, dev194209.

11. Davey, M. G., McTeir, L., Barrie, A. M., Freem, L. J., and Stephen, L. A. (2014). Loss of cilia causes embryonic lung hypoplasia, liver fibrosis, and cholestasis in the talpid 3 ciliopathy mutant. Organogenesis 10, 177–185.

12. Delling, M., DeCaen, P. G., Doerner, J. F., Febvay, S., and Clapham, D. E. (2013). Primary cilia are specialized calcium signalling organelles. Nature 504, 311–314.

13. Fernandes-Silva, H., Correia-Pinto, J., and Moura, R. S. (2017). Canonical sonic hedgehog signaling in early lung development. Journal of developmental biology 5, 3.

14. Follit, J. A., Tuft, R. A., Fogarty, K. E., and Pazour, G. J. (2006). The intraflagellar transport protein IFT20 is associated with the Golgi complex and is required for cilia assembly. Molecular biology of the cell 17, 3781–3792.

15. Goggolidou, P., L. Stevens, J., Agueci, F., Keynton, J., Wheway, G., Grimes, D. T., Patel, S. H., Hilton, H., Morthorst, S. K., and DiPaolo, A. (2014). ATMIN is a transcriptional regulator of both lung morphogenesis and ciliogenesis. Development 141, 3966–3977.

16. Gontan, C., de Munck, A., Vermeij, M., Grosveld, F., Tibboel, D., and Rottier, R. (2008). Sox2 is important for two crucial processes in lung development: branching morphogenesis and epithelial cell differentiation. Developmental biology 317, 296–309.

17. Goodwin, K., Mao, S., Guyomar, T., Miller, E., Radisky, D. C., Košmrlj, A., and Nelson, C. M. (2019). Smooth muscle differentiation shapes domain branches during mouse lung development. Development 146, dev181172.

18. Goodwin, K., and Nelson, C. M. (2020). Branching morphogenesis. Development 147, dev184499.

19. Goss, A. M., Tian, Y., Tsukiyama, T., Cohen, E. D., Zhou, D., Lu, M. M., Yamaguchi, T. P., and Morrisey, E. E. (2009). Wnt2/2b and β-catenin signaling are necessary and sufficient to specify lung progenitors in the foregut. Developmental cell 17, 290–298.

20. Grindley, J. C., Bellusci, S., Perkins, D., and Hogan, B. L. (1997). Evidence for the Involvement of theGliGene Family in Embryonic Mouse Lung Development. Developmental biology 188, 337–348.

21. Harfe, B. D., Scherz, P. J., Nissim, S., Tian, H., McMahon, A. P., and Tabin, C. J. (2004). Evidence for an Expansion-Based Temporal Shh Gradient in Specifying Vertebrate Digit Identities. Cell 118, 517–528.

22. Haycraft, C. J., Banizs, B., Aydin-Son, Y., Zhang, Q., Michaud, E. J., and Yoder, B. K. (2005). Gli2 and Gli3 localize to cilia and require the intraflagellar transport protein polaris for processing and function. PLoS genetics 1, e53.

23. Haycraft, C. J., Zhang, Q., Song, B., Jackson, W. S., Detloff, P. J., Serra, R., and Yoder, B. K. (2007). Intraflagellar transport is essential for endochondral bone formation.

24. Henderson, R., Bellusci, S., Winnier, G., Oikawa, T., and Hogan, B. L. M. (1996). EVIDENCE FROM NORMAL EXPRESSION AND TARGETED MISEXPRESSION THAT BONE MORPHOGENETIC PROTEIN-4 (BMP-4) PLAYS A ROLE IN MOUSE LUNG MORPHOGENESIS.• 1992. Pediatric Research 39, 335–335.

25. Herriges, M., and Morrisey, E. E. (2014). Lung development: orchestrating the generation and regeneration of a complex organ. Development 141, 502–513.

26. Heydeck, W., and Liu, A. (2011). PCP effector proteins inturned and fuzzy play nonredundant roles in the patterning but not convergent extension of mammalian neural tube. Developmental Dynamics 240, 1938–1948.

27. Hilgendorf, K. I., Johnson, C. T., and Jackson, P. K. (2016). The primary cilium as a cellular receiver: organizing ciliary GPCR signaling. Current opinion in cell biology 39, 84–92.

28. Huangfu, D., and Anderson, K. V. (2005). Cilia and Hedgehog responsiveness in the mouse. Proceedings of the National Academy of Sciences 102, 11325–11330.

29. Huangfu, D., Liu, A., Rakeman, A. S., Murcia, N. S., Niswander, L., and Anderson, K. V. (2003). Hedgehog signalling in the mouse requires intraflagellar transport proteins. Nature 426, 83–87.

30. Jaslove, J. M., Goodwin, K., Sundarakrishnan, A., Spurlin III, J. W., Mao, S., Košmrlj, A., and Nelson, C. M. (2022). Transmural pressure signals through retinoic acid to regulate lung branching. Development 149, dev199726.

31. Jonassen, J. A., San Agustin, J., Follit, J. A., and Pazour, G. J. (2008). Deletion of IFT20 in the mouse kidney causes misorientation of the mitotic spindle and cystic kidney disease. The Journal of cell biology 183, 377–384.

32. Kim, H. Y., Pang, M.-F., Varner, V. D., Kojima, L., Miller, E., Radisky, D. C., and Nelson, C. M. (2015). Localized smooth muscle differentiation is essential for epithelial bifurcation during branching morphogenesis of the mammalian lung. Developmental cell 34, 719–726.

33. Kumar, M. E., Bogard, P. E., Espinoza, F. H., Menke, D. B., Kingsley, D. M., and Krasnow, M. A. (2014). Defining a mesenchymal progenitor niche at single-cell resolution. Science 346, 1258810.

34. Lee, H., and Ko, H. W. (2020). Cell cycle-related kinase is a crucial regulator for ciliogenesis and Hedgehog signaling in embryonic mouse lung development. BMB reports 53, 367.

35. Li, Y., Zhang, H., Choi, S. C., Litingtung, Y., and Chiang, C. (2004). Sonic hedgehog signaling regulates Gli3 processing, mesenchymal proliferation, and differentiation during mouse lung organogenesis. Developmental biology 270, 214–231.

36. Litingtung, Y., Lei, L., Westphal, H., and Chiang, C. (1998). Sonic hedgehog is essential to foregut development. Nature genetics 20, 58–61.

37. Liu, A., Wang, B., and Niswander, L. A. (2005). Mouse intraflagellar transport proteins regulate both the activator and repressor functions of Gli transcription factors.

38. Liu, J., and Liu, A. (2013). Immunohistochemistry and RNA in situ hybridization in mouse brain development. In "Brain Development: Methods and Protocols", pp. 269–283. Springer.

39. Liu, J., and Liu, A. (2019). Immunohistochemistry and RNA in situ hybridization in mouse brain development. In "Brain Development: Methods and Protocols", pp. 475–489. Springer.

40. Liu, J., Zeng, H., and Liu, A. (2015). The loss of Hh responsiveness by a non-ciliary Gli2 variant. Development 142, 1651–1660.

41. Mill, P., Christensen, S. T., and Pedersen, L. B. (2023). Primary cilia as dynamic and diverse signalling hubs in development and disease. Nature Reviews Genetics 24, 421–441.

42. Miller, L. A. D., Wert, S. E., Clark, J. C., Xu, Y., Perl, A. K. T., and Whitsett, J. A. (2004). Role of Sonic hedgehog in patterning of tracheal–bronchial cartilage and the peripheral lung. Developmental dynamics: an official publication of the American Association of Anatomists 231, 57–71.

43. Mohr-Allen, S. R., Gleghorn, J. P., and Varner, V. D. (2025). Fluid secretion and luminal pressure control lateral branching morphogenesis in the embryonic avian lung. Developmental biology 520, 251–263.

44. Morrisey, E. E., and Hogan, B. L. (2010). Preparing for the first breath: genetic and cellular mechanisms in lung development. Developmental cell 18, 8–23.

45. Motoyama, J., Liu, J., Mo, R., Ding, Q., Post, M., and Hui, C.-c. (1998). Essential function of Gli2 and Gli3 in the formation of lung, trachea and oesophagus. Nature genetics 20, 54–57.

46. Murcia, N. S., Richards, W. G., Yoder, B. K., Mucenski, M. L., Dunlap, J. R., and Woychik, R. P. (2000). The Oak Ridge Polycystic Kidney (orpk) disease gene is required for left-right axis determination. Development 127, 2347–2355.

47. Nauli, S. M., Alenghat, F. J., Luo, Y., Williams, E., Vassilev, P., Li, X., Elia, A. E., Lu, W., Brown, E. M., and Quinn, S. J. (2003). Polycystins 1 and 2 mediate mechanosensation in the primary cilium of kidney cells. Nature genetics 33, 129–137.

48. Nauli, S. M., Kawanabe, Y., Kaminski, J. J., Pearce, W. J., Ingber, D. E., and Zhou, J. (2008). Endothelial cilia are fluid shear sensors that regulate calcium signaling and nitric oxide production through polycystin-1. Circulation 117, 1161–1171.

49. Navis, A., and Nelson, C. M. (2016). Pulling together: Tissue-generated forces that drive lumen morphogenesis. *In* "Seminars in cell & developmental biology", Vol. 55, pp. 139–147. Elsevier.

50. Nelson, C. M., Gleghorn, J. P., Pang, M.-F., Jaslove, J. M., Goodwin, K., Varner, V. D., Miller, E., Radisky, D. C., and Stone, H. A. (2017). Microfluidic chest cavities reveal that transmural pressure controls the rate of lung development. Development 144, 4328–4335.

51. Ochieng, J. K., Schilders, K., Kool, H., Boerema-De Munck, A., Buscop-Van Kempen, M., Gontan, C., Smits, R., Grosveld, F. G., Wijnen, R. M., and Tibboel, D. (2014). Sox2 regulates the emergence of lung basal cells by directly activating the transcription of Trp63. American journal of respiratory cell and molecular biology 51, 311–322.

52. Paramore, S. V., Goodwin, K., Fowler, E. W., Devenport, D., and Nelson, C. M. (2024a). Mesenchymal Vangl1 and Vangl2 facilitate airway elongation and widening independently of the planar cell polarity complex. Development 151, dev202692.

53. Paramore, S. V., Trenado-Yuste, C., Sharan, R., Nelson, C. M., and Devenport, D. (2024b). Vangl-dependent mesenchymal thinning shapes the distal lung during murine sacculation. Developmental cell 59, 1302–1316. e5.

54. Pazour, G. J., Dickert, B. L., Vucica, Y., Seeley, E. S., Rosenbaum, J. L., Witman, G. B., and Cole, D. G. (2000). Chlamydomonas IFT 88 and its mouse homologue, polycystic kidney disease gene Tg 737, are required for assembly of cilia and flagella. The Journal of cell biology 151, 709–718.

55. Pazour, G. J., Quarmby, L., Smith, A. O., Desai, P. B., and Schmidts, M. (2020). Cilia in cystic kidney and other diseases. Cell Signal 69, 109519.

56. Pepicelli, C. V., Lewis, P. M., and McMahon, A. P. (1998). Sonic hedgehog regulates branching morphogenesis in the mammalian lung. Current biology 8, 1083–1086.

57. Praetorius, H., and Spring, K. R. (2003). Removal of the MDCK cell primary cilium abolishes flow sensing. The Journal of membrane biology 191, 69–76.

58. Rankin, S. A., Han, L., McCracken, K. W., Kenny, A. P., Anglin, C. T., Grigg, E. A., Crawford, C. M., Wells, J. M., Shannon, J. M., and Zorn, A. M. (2016). A retinoic acid-hedgehog cascade coordinates mesoderm-inducing signals and endoderm competence during lung specification. Cell reports 16, 66–78.

59. Rohatgi, R., Milenkovic, L., and Scott, M. P. (2007). Patched1 regulates hedgehog signaling at the primary cilium. Science 317, 372–376.

60. Sekine, K., Ohuchi, H., Fujiwara, M., Yamasaki, M., Yoshizawa, T., Sato, T., Yagishita, N., Matsui, D., Koga, Y., and Itoh, N. (1999). Fgf10 is essential for limb and lung formation. Nature genetics 21, 138–141.

61. Šošić, D., Richardson, J. A., Yu, K., Ornitz, D. M., and Olson, E. N. (2003). Twist regulates cytokine gene expression through a negative feedback loop that represses NF-κB activity. Cell 112, 169–180.

62. Tong, Y., Park, S. H., Wu, D., Xu, W., Guillot, S. J., Jin, L., Li, X., Wang, Y., Lin, C. S., and Fu, Z. (2017). An essential role of intestinal cell kinase in lung development is linked to the perinatal lethality of human ECO syndrome. FEBS letters 591, 1247–1257.

63. Ustiyan, V., Bolte, C., Zhang, Y., Han, L., Xu, Y., Yutzey, K. E., Zorn, A. M., Kalin, T. V., Shannon, J. M., and Kalinichenko, V. V. (2018). FOXF1 transcription factor promotes lung morphogenesis by inducing cellular proliferation in fetal lung mesenchyme. Developmental biology 443, 50–63.

64. Vasileva, V. Y., Sultanova, R. F., Sudarikova, A. V., and Ilatovskaya, D. V. (2021). Insights Into the Molecular Mechanisms of Polycystic Kidney Diseases. Front Physiol 12, 693130.

65. Young, R. E., Jones, M.-K., Hines, E. A., Li, R., Luo, Y., Shi, W., Verheyden, J. M., and Sun, X. (2020). Smooth muscle differentiation is essential for airway size, tracheal cartilage segmentation, but dispensable for epithelial branching. Developmental cell 53, 73–85. e5.

66. Yu, K., Xu, J., Liu, Z., Sosic, D., Shao, J., Olson, E. N., Towler, D. A., and Ornitz, D. M. (2003). Conditional inactivation of FGF receptor 2 reveals an essential role for FGF signaling in the regulation of osteoblast function and bone growth.

67. Zeng, H., Ali, S., Sebastian, A., Ramos-Medero, A. S., Albert, I., Dean, C., and Liu, A. (2024). CPLANE protein INTU regulates growth and patterning of the mouse lungs through cilia-dependent Hh signaling. Developmental biology 515, 92–101.

68. Zeng, H., Jia, J., and Liu, A. (2010). Coordinated translocation of mammalian Gli proteins and suppressor of fused to the primary cilium. PloS one 5, e15900.

69. Zhang, W., Menke, D. B., Jiang, M., Chen, H., Warburton, D., Turcatel, G., Lu, C.-H., Xu, W., Luo, Y., and Shi, W. (2013). Spatial-temporal targeting of lung-specific mesenchyme by a Tbx4 enhancer. BMC biology 11, 111.

